# Genetic Basis of Cefiderocol Polyclonal Heteroresistance in *Pseudomonas aeruginosa*

**DOI:** 10.64898/2026.12.06.771800

**Authors:** Donghoon Kang, George W.F. Gulde, Philip C. Thornton, Rodrigo P. Baptista, Michael J. Satlin, Meggie Wang, Natalia V. Kirienko, Carolyn L. Cannon, Cesar A. Arias, William R. Miller

**Affiliations:** Division of Infectious Diseases, Houston Methodist Hospital, Houston, Texas USA; Center for Infectious Diseases, Houston Methodist Research Institute, Houston, Texas, USA; Department of Medicine, Weill Cornell Medical College, New York, New York, USA; Department of BioSciences, Rice University, Houston, Texas, USA; Department of Microbial Pathogenesis and Immunology, Texas A&M Health Science Center, College Station, Texas, USA

## Abstract

*Pseudomonas aeruginosa* is a Gram-negative, multidrug-resistant pathogen and one of the leading causes of chronic lung infections in individuals with cystic fibrosis (CF) or non-CF bronchiectasis. Clinical isolates from these patients frequently exhibit hypermutator phenotypes from mutations in DNA repair pathways. Previous studies have attributed hypermutability to antibiotic polyclonal heteroresistance, where population heterogeneity is driven by a fraction of drug-resistant, genetically distinct clones. In this study, we demonstrate that hypermutators drive cefiderocol (FDC) polyclonal heteroresistance across two panels of CF and non-CF isolates. FDC-resistant subpopulations within these strains predominantly harbor mutations in FDC uptake pathways (TonB-dependent receptors) rather than those that affect multidrug efflux or AmpC activity. FDC heteroresistance was also significantly associated with preexisting mutations that impair drug import, and in a laboratory strain of *P. aeruginosa*, disruption of the DNA mismatch repair system in a mutant with decreased FDC susceptibility recapitulated polyclonal heteroresistance. We also examined whether β-lactamase inhibitors sensitized heteroresistant isolates to FDC. In the majority of strains tested, inhibition of AmpC by avibactam was sufficient to limit the emergence of FDC-resistant subpopulations, but greater suppressive activity was observed with the simultaneous inhibition of AmpC and penicillin binding protein 2 (PBP2) by the dual-action inhibitor zidebactam, demonstrating that synergistic inhibition of multiple PBPs may be an effective therapeutic strategy against polyclonal heteroresistance.

**Importance:** Difficult-to-treat resistance *Pseudomonas aeruginosa* infections with reduced susceptibility to front-line antipseudomonal β-lactam and fluoroquinolone antibiotics represent a therapeutic challenge. The need for prolonged or repeated courses of antimicrobials in chronic infections exacerbates this problem. The siderophore cephalosporin cefiderocol possesses potent activity against the majority of resistant *P. aeruginosa*; however, treatment failure due to the emergence of cefiderocol resistance remains a growing concern. Heteroresistance, or the presence of a resistant subpopulation of bacteria in a susceptible background, escapes detection by the traditional susceptibility testing used to select antibiotic therapy in clinical practice and may contribute to therapeutic failures. In this work, we identify the mechanistic basis of cefiderocol heteroresistance in clinical *P. aeruginosa* isolates and demonstrate treatment regimens targeting multiple penicillin binding proteins can suppress this phenotype in host simulated media in vitro. These findings have implications for our understanding of the emergence and treatment of antibiotic-resistant *P. aeruginosa*.

## Introduction

*Pseudomonas aeruginosa* is a Gram-negative, opportunistic human pathogen and one of the leading causes of multidrug-resistant, nosocomial infections (1). In addition to causing life-threatening acute infections (e.g.: ventilator-associated pneumonia, bloodstream infections) in intensive care units, *P. aeruginosa* also notoriously causes chronic lung infections in individuals with cystic fibrosis (CF) or patients with non-cystic fibrosis bronchiectasis (NCFB) (2). Patients with CF or NCFB often experience recurrent infections due to the accumulation of thick mucus in the respiratory tract that cannot be cleared with ciliary movement, providing a niche for bacterial pathogens such as *P. aeruginosa* (3).

One of the genetic hallmarks of *P. aeruginosa* during chronic lung infection is hypermutability, contributing to the diverse microbial community of genomically and phenotypically heterogenous populations within the CF lung (4–6). Studies have reported that ∼15 to 50% of *P. aeruginosa* CF isolates exhibit hypermutability, and a similar fraction of CF patients are colonized by hypermutators (7–12). Hypermutators are also frequently isolated in patients with NCFB (13). These isolates typically harbor mutations that disrupt the DNA mismatch repair (MMR) system (*mutS*, *mutL*, *uvrD*) (8, 9, 11, 14, 15) or less frequently the base excision repair (BER) system (*mutY*, *mutT*, *mutM*) (16). In addition to conferring genetic versatility to the pathogen, hypermutator phenotypes have been associated with antibiotic heteroresistance, specifically polyclonal (or stable) heteroresistance (17). These heterogenous populations of distinct clones with varying levels of antimicrobial susceptibility may result in a drug-resistant subpopulation orders of magnitude greater than the typical bacterial mutation rate. This is in contrast to monoclonal (or unstable) heteroresistance where a resistant subpopulation emerges with a transient transcriptomic profile driven by stochastic variations in gene copy number or expression (18). Heteroresistant isolates generally appear susceptible by standard laboratory testing methods (e.g.: disk diffusion, broth microdilution) and require a population analysis profile (PAP) assay for detection, where serial dilutions of bacterial culture are exposed to various concentrations of antibiotic on agar medium to determine the presence of a resistant subpopulation (19). Because this assay is not routinely performed by diagnostic laboratories, the prevalence of heteroresistant isolates remains largely unknown while clinical case reports continue to attribute antibiotic heteroresistance to treatment failure (20).

Recent studies have indicated that cefiderocol (FDC), a siderophore-cephalosporin conjugate drug, is highly likely to select for heteroresistance (21–23). FDC is generally reserved for extensively drug-resistant (XDR) *P. aeruginosa* infections with resistance to other antipseudomonal β-lactams including the β-lactam/β-lactamase inhibitor combinations ceftazidime-avibactam, ceftolozane-tazobactam, and imipenem-relebactam (24). FDC was designed to overcome nearly all intrinsic and acquired β-lactam resistance mechanisms in *P. aeruginosa*, remaining active against strains that exhibit outer membrane porin (OprD) loss or hyperactive efflux activity (by overexpression of *mexAB*-*oprM*), harbor mutations that derepress the chromosomal cephalosporinase gene *ampC*, or have acquired additional β-lactamases such as serine carbapenemases or metallo-β-lactamases (25–27). The cephalosporin antibiotic core is linked to a catechol moiety (found in several bacterial siderophores) that facilitates ferric iron chelation and allows the drug to enter the pathogen via TonB-dependent siderophore receptors that are highly expressed under iron restrictive host conditions (28). FDC can utilize several receptors expressed by *P. aeruginosa* such as the catecholate siderophore receptors PirA and PiuA and ferripyochelin receptor FptA among others (29). Resistance to FDC is primarily driven by the inactivation of these siderophore uptake pathways in concert with increased multidrug efflux and AmpC activity (30, 31). Interestingly, recent surveys have reported that FDC resistance and heteroresistance are frequently observed even in *P. aeruginosa* isolates collected prior to the introduction of FDC into clinical practice but have not further examined the mechanism of heteroresistance in these strains (21–23).

In this study, we examined the genetic basis of FDC heteroresistance across two panels of clinical isolates: carbapenem-resistant non-CF isolates from the Prospective Observational Pseudomonas (POP) study and multidrug-resistant isolates from pediatric CF patients. Hypermutators drove FDC polyclonal heteroresistance across both cohorts, but more frequently among CF isolates. By introducing mutations analogous to those found in clinical isolates, we were able to recapitulate FDC heteroresistance in a laboratory strain of *P. aeruginosa*. Finally, we demonstrated that targeting multiple PBPs using the β-lactam enhancer zidebactam can synergize with FDC to suppress the emergence of drug-resistant subpopulations in heteroresistant strains *in vitro*.

## Results

### Carbapenem-resistant clinical isolates with a hypermutator phenotype exhibit FDC polyclonal heteroresistance

We previously surveyed carbapenem-resistant *P. aeruginosa* isolates from the Prospective Observational Pseudomonas (POP) study for FDC susceptibility and identified ∼15% of strains (n = 28/186) that exhibit heteroresistance (22). Genomic analysis revealed that FDC heteroresistance was significantly associated with major mutations (indel, frameshift, nonsense) in the DNA mismatch repair genes *mutS* or *mutL* that confer hypermutability **(Fig. 1A)**. To confirm the hypermutator phenotype, we quantified the frequency of spontaneous resistant mutants upon rifampicin exposure. Rifampicin resistance is primarily mediated by mutations in a single gene, *rpoB*, encoding the β-chain of RNA polymerase, and has been widely used to indirectly measure *P. aeruginosa* mutation rates in cystic fibrosis isolates (7–9, 11, 12, 14, 15). Consistent with these studies, *P. aeruginosa* hypermutators (*mutS* and *mutL* transposon insertion mutants from MPAO1) had rifampicin resistance frequencies within 10^-6^ CFU/mL, which was at least 50-fold higher than that of the parental strain **(Fig. 1B)**. Strains carrying mutations in *mutS* or *mutL* from the POP cohort also exhibited mutation frequencies within 10^-6^ CFU/mL **(Fig. 1C)**. Among the FDC-heteroresistant isolates, we identified additional hypermutators carrying missense mutations in *mutS*, *mutL*, *mutT*, or *mutM* that were absent in the three reference strains, PA14, PAO1, and ATCC 27853 **(Table S1)**. We postulated that FDC-heteroresistant hypermutators would exhibit polyclonal heteroresistance driven by genomic heterogeneity in FDC resistance pathways. Thus, we randomly selected six representative heteroresistant isolates and performed a population analysis profile (PAP) assay to select for FDC-resistant subpopulations **(Fig. 1D)**. Three of the strains were non-hypermutators harboring acquired β-lactamases, specifically the New Delhi metallo-β-lactamase or Vietnamese extended-spectrum β-lactamase, that were previously associated with FDC heteroresistance (22). None of the hypermutators had acquired β-lactamase enzymes. To determine whether these strains exhibited monoclonal or polyclonal heteroresistance, we cultured subpopulations selected at 8 µg/mL (corresponding to the FDC resistance breakpoint (32)) in drug-free medium and performed a repeat PAP assay. Only subpopulations from hypermutators exhibited >1-log, significantly higher survival on FDC than their parental strains **(Fig. 1E)**, indicating a stable shift in antibiotic activity characteristic of polyclonal heteroresistance.

**Figure 1.**
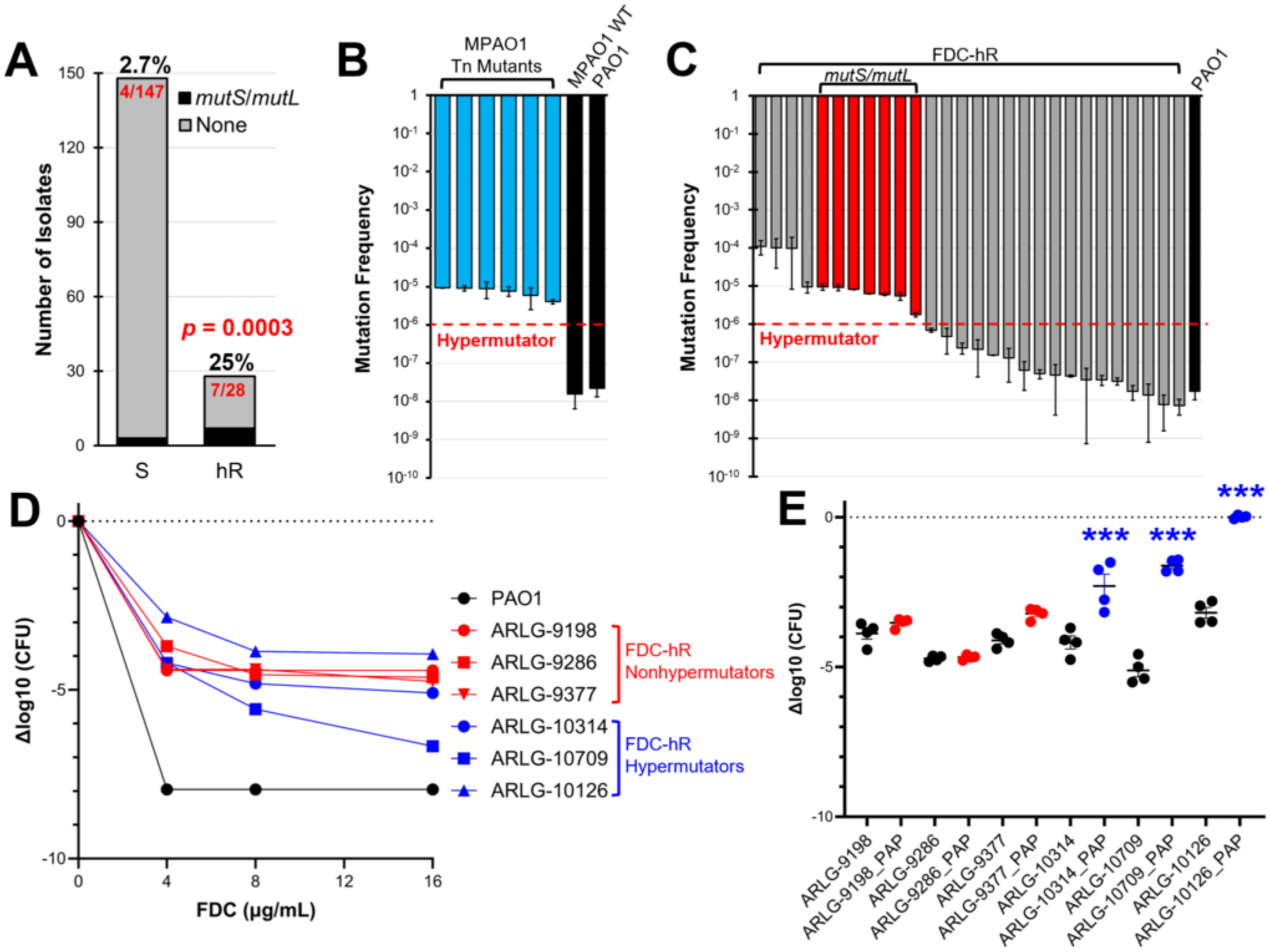
Hypermutators drive FDC polyclonal heteroresistance in clinical carbapenem-resistant *P. aeruginosa* isolates. **(A)** Number of FDC-susceptible or heteroresistant isolates from the Prospective Observational Pseudomonas (POP) study with major mutations (indel, nonsense, frameshift) in *mutS* or *mutL*. **(B)** Frequency of spontaneous rifampicin-resistant mutants in MPAO1 *mutS* or *mutL* transposon insertion mutants (PW2833, PW4488, PW5709, PW7148, PW9323, PW9325) (blue), and laboratory reference strains MPAO1 and PAO1 (ATCC 15692) (black). **(C)** Frequency of spontaneous rifampicin-resistant mutants in FDC-heteroresistant POP isolates (gray, red) and laboratory strain PAO1 (black). Red bars correspond to strains harboring mutations in *mutS* or *mutL*. **(D)** FDC PAP curves for representative FDC-heteroresistant non-hypermutators (red) and FDC-heteroresistant hypermutators (blue). **(E)** Bacterial population (CFU/mL) on Mueller-Hinton agar supplemented with 8 µg/mL FDC, relative (Δ) to that of no drug control, after 24 h growth. Black: parental strains. Red: subpopulations from non-hypermutators selected on 8 µg/mL FDC **(D)** passaged in antibiotic-free medium. Blue: subpopulations from hypermutators selected on 8 µg/mL FDC **(D)** passaged in antibiotic-free medium. Enrichment analysis in **A** was performed by Fisher’s Exact Test. Error bars in **B** and **C** represent SEM from two biological replicates. *** in **E** corresponds to *p* < 0.0001 based on one-way ANOVA with Sidak’s multiple comparisons test.

To determine whether these subpopulations represented distinct clones harboring mutations that affect FDC susceptibility, we performed high-coverage (1000X), short-read whole genome sequencing on these populations and computed the allelic frequencies for each gene involved in FDC uptake, hydrolysis, or efflux. We observed enrichment of nonsynonymous mutations across multiple pathways in FDC-selected subpopulations from hypermutators (average 32 mutations) with substantially fewer mutations in those from non-hypermutators (average 1 mutation) **(Table S2)**. Most of the mutations predicted to impair FDC import were in the catecholate siderophore and ferripyochelin uptake pathways, but the dominant allele driving changes in FDC susceptibility varied by strain. In ARLG-10314, this was mediated primarily through de novo acquisition of frameshift mutations in *pirR* (34), which were found in 74% of the reads. ARLG-10709 harbored a preexisting frameshift mutation in *pirR*, and the FDC-resistant subpopulation acquired additional mutations targeting *piuA/D* and *piuC*. The remaining strain (ARLG-10126) acquired loss-of-function mutations in predominantly *piuC*, with lesser frequency of mutations in *pirR* and *piuA/D*.

Genes involved in ferripyochelin uptake (*fptA*, *pchR*) were the second most targeted pathway in two strains, while no mutations were observed in the remaining isolate. Mutations in other xenosiderophore uptake pathways (*femIRA*, *optJ*, *chtA*, *pfuA*) represented minor alleles in FDC-resistant subpopulations. Interestingly, in ARLG-10314, FDC also selected for mutations inactivating *tonB1*, encoding the TonB transmembrane energy transducer required for siderophore utilization and bacterial growth under iron restriction (35–37). One hypermutator acquired several amino acid substitutions in AmpC, including one (G183D) previously described to decrease FDC susceptibility (31) that represented ∼20% of the reads. Another isolate acquired frameshift mutations in *mpl* (2.4% of reads), which was previously attributed to a derepressed *ampC* phenotype (33). For non-hypermutators, mutations in TonB-dependent receptor genes were found in only one isolate that acquired two mutations in the *femRI* pathway in less than 5% of the population following FDC exposure. The remaining non-hypermutators acquired single missense mutations in *ampDh3* or *ampC*. Furthermore, because these isolates were carbapenem-resistant, four out of six strains had preexisting mutations disrupting *oprD*. FDC exposure selected for nonsense mutations in *oprD*, but only in the hypermutator strain. These mutations in FDC resistance determinants in subpopulations of hypermutators indicated that genomic heterogeneity drove polyclonal heteroresistance in these strains.

### FDC heteroresistance is associated with hypermutability in clinical CF isolates

Because *P. aeruginosa* strains from CF patients are frequently identified as hypermutators, we hypothesized that CF isolates would be at high risk for FDC heteroresistance. We surveyed a panel of 64 deidentified isolates from pediatric CF patients collected prior to cefiderocol approval (38) for hypermutability via rifampicin screening and FDC heteroresistance by FDC-containing agar screen at 8 µg/mL **(Fig. 2A)**. For screen hits (hypermutators, candidates for heteroresistance) and representative FDC-susceptible isolates, we performed FDC PAP assays **(Fig. 2B)**, identifying 12 strains that met at least one of two previously established definitions for heteroresistance: PAP area under the curve (PAP-AUC) > 80 (n = 11/12) or surviving subpopulation within 10^-6^ CFU/mL at the resistance breakpoint of 8 µg/mL (n = 11/12) (19, 21). We also confirmed that these 12 strains appeared susceptible to FDC by standard broth microdilution (minimum inhibitory concentration (MIC) ≤ 4 µg/mL – **Fig. 2C**) and disk diffusion (zone of inhibition > 18 mm – **Fig. 2D**) assays based on Clinical and Laboratory Standards Institute (CLSI) guidelines (32). All remaining isolates were also susceptible by disk diffusion testing **(Fig. 2D)**. However, heteroresistant isolates generally displayed smaller FDC disk diffusion diameters **(Fig. 2D)**, and we observed significant correlation between PAP-AUC (representing the size of the resistant subpopulation) and reduced disk diameter **(Fig. 2E)**. We also examined whether FDC-heteroresistant isolates were less susceptible to other antipseudomonal β-lactam antibiotics: aztreonam, cefepime, ceftazidime, meropenem, and piperacillin-tazobactam. Nonsusceptibility to these drugs (intermediate or resistant according to medical laboratory testing (38)) was not significantly associated with FDC heteroresistance **(Fig. S1)**.

**Figure 2.**
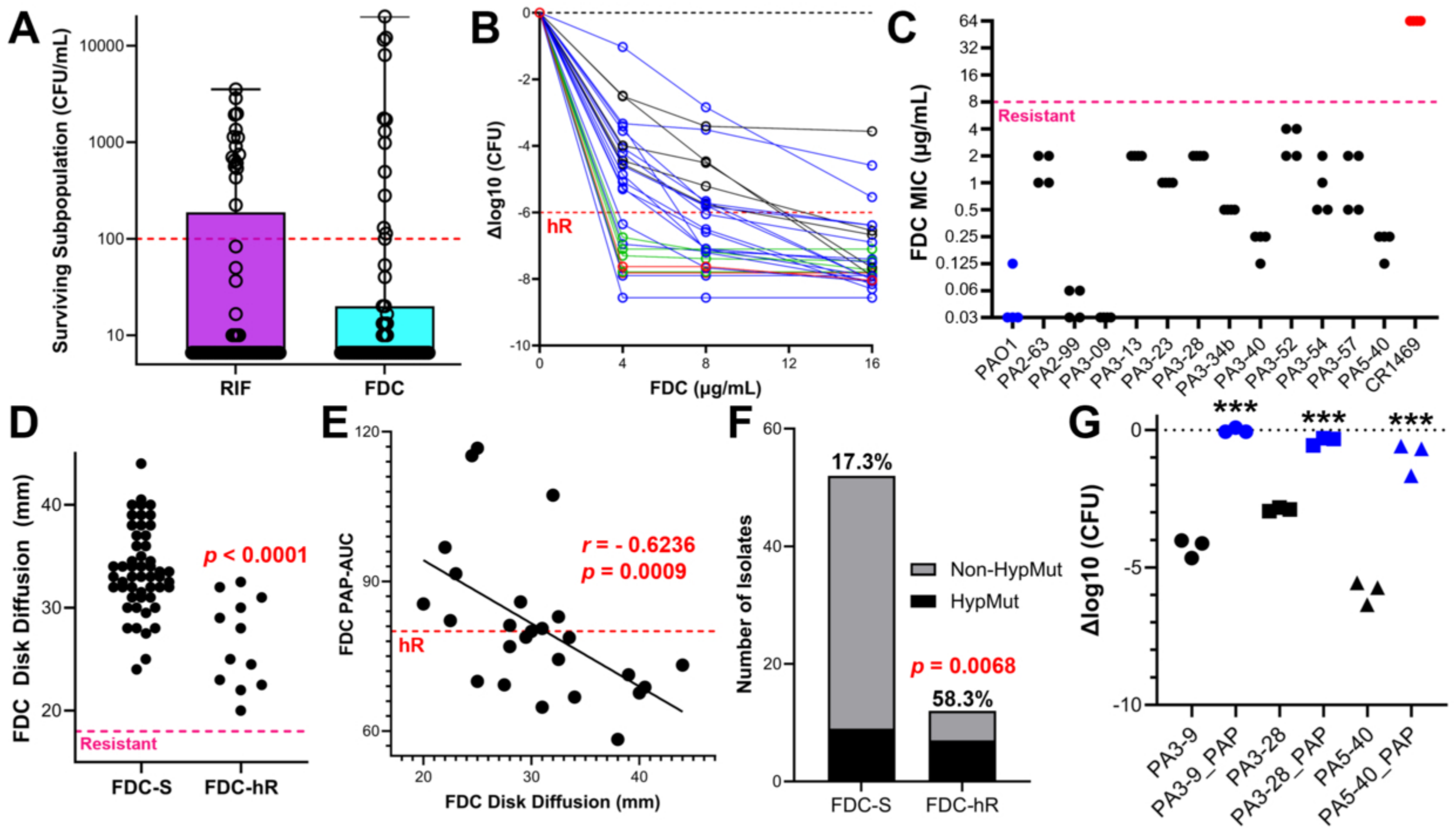
Prevalence of FDC-heteroresistant hypermutators among *P. aeruginosa* CF isolates. **(A)** Number of colonies grown on Mueller-Hinton agar supplemented with 300 µg/mL rifampicin or 8 µg/mL FDC from a standard inoculum of 10^8^ CFU/mL for 64 pediatric CF isolates. Red line represents threshold for hypermutability and FDC heteroresistance. **(B)** FDC PAP curves for hypermutators (blue), non-hypermutator candidates for FDC heteroresistance (black), representative FDC-susceptible CF isolates (green), and laboratory strains PA14 and PAO1 (red). **(C)** FDC MICs by broth microdilution in iron-depleted Mueller-Hinton broth measured after 18 h growth for isolates that met the criteria for FDC heteroresistance by PAP. PAO1: susceptible laboratory strain. CR1469: resistant clinical isolate (63). Dotted line: CLSI-endorsed resistance breakpoint. **(D)** FDC disk diffusion diameters for FDC-susceptible or heteroresistant isolates measured after 24 h growth. Dotted line: CLSI-endorsed resistance threshold. **(E)** Correlation between PAP area under the curve (PAP-AUC) from **B** and FDC disk diffusion diameters from **D**. Dotted line represents threshold for FDC heteroresistance (PAP-AUC > 80). **(F)** Number of FDC-susceptible or heteroresistant CF isolates with major mutations (nonsense, frameshift, transpositions) in *mutS* or *mutL*. **(G)** Bacterial population (CFU/mL) on Mueller-Hinton agar supplemented with 8 µg/mL FDC, relative (Δ) to that of no drug control, after 24 h growth. Black: parental strains. Blue: subpopulations from three representative hypermutators selected on 8 µg/mL FDC **(B)** passaged in antibiotic-free medium. Group comparison in **D** was performed by Mann-Whitney test. Correlation analysis in **E** was performed by Spearman’s rank correlation test. Enrichment analysis in **F** was performed by Fisher’s Exact Test. *** in **G** corresponds to *p* < 0.0001 based on one-way ANOVA with Sidak’s multiple comparisons test.

Consistent with our hypothesis, a considerable proportion (n = 16/64, 25%) of CF isolates were hypermutators **(Fig. 2F)**, nearly all harboring frameshift or nonsense mutations in *mutS* or *mutL* (n = 15/16) **(Table 1)**. The remaining isolate harbored a missense mutation in *mutS* (R29C) with no other mutations in DNA repair pathways **(Table S1)**. We observed significant enrichment of hypermutators (n = 7/12, 58.3%) in FDC-heteroresistant isolates as compared to susceptible strains (n = 9/52, 17.3%) **(Fig. 2F**, **Table 1)**. For three representative heteroresistant hypermutators (PA3-9, PA3-28, PA5-40), we grew subpopulations from PAP in drug-free medium and reassessed their population profiles. These subpopulations exhibited >1-log, significantly higher survival on FDC than their parental strains **(Fig. 2G)**, similarly to polyclonal heteroresistant strains from the POP cohort **(Fig. 1E)**.

**Table 1.** Enrichment analysis of preexisting mutations in FDC resistance pathways for FDC-heteroresistant isolates and hypermutators.

| **Pathway** | **FDC-S<br>(N=52)** | **FDC-hR<br>(N=12)** | **P-Value** | **Non-Hypermutators<br>(N=48)** | **Hypermutators<br>(N=16)** | **P-Value** |
|---|---|---|---|---|---|---|
| DNA Mismatch Repair (*mutS*, *mutL*) | 8 (15.4%) | 7 (58.3%) | **0.0042** | 0 (0%) | 15 (93.8%) | **< 0.0001** |
| Pir Catechol Uptake (*pirR*, *pirS*, *pirA*, *piuA/D*, *piuC*) | 4 (7.7%) | 6 (50%) | **0.0018** | 3 (6.3%) | 7 (43.8%) | **0.0014** |
| Pyochelin Biosynthesis (*pchR*, *fptA*, *pchABCDEFG*) | 8 (15.4%) | 6 (50%) | **0.017** | 9 (18.8%) | 5 (31.3%) | 0.3121 |
| *ampC* Regulation (*mpl*, *ampD*, *ampDh2*, *ampDh3*, *dacB*) | 12 (23.1%) | 3 (25%) | >0.9999 | 10 (20.8%) | 5 (31.3%) | 0.4976 |
| *mexAB* Multidrug Efflux Regulation (*mexR*, *nalD*) | 7 (13.5%) | 1 (8.3%) | >0.9999 | 5 (10.4%) | 3 (18.8%) | 0.4011 |
| Outer Membrane Porin OprD (*oprD*) | 19 (36.5%) | 9 (75%) | **0.0233** | 16 (33.3%) | 12 (75%) | **0.0075** |

Enrichment analysis was performed by Fisher’s exact test. Details of each mutation for each strain are available in **Table S3**.

### Heteroresistant CF isolates harbor preexisting mutations in FDC import pathways

For both POP **(Fig. 1A)** and CF **(Fig. 2F)** isolates, hypermutability was significantly associated with, but not sufficient for FDC heteroresistance. Because heteroresistant strains exhibited decreased FDC susceptibility **(Fig. 2D)** (22), we investigated whether these strains harbored preexisting mutations in FDC resistance pathways. We limited the analysis to genes expected to affect FDC susceptibility if inactivated by nonsense or frameshift mutations or large in-frame insertions or deletions. Based on this analysis, we identified several pathways that were predicted to be inactivated in at least 10% of isolates **(Fig. 3A)**. FDC heteroresistance was significantly associated with mutations that decrease susceptibility by impairing drug import, specifically those in the catecholate siderophore (predominantly *pirR* (34, 39)) and ferripyochelin (pyochelin biosynthetic genes (30, 40)) uptake pathways. Heteroresistance was also significantly associated with mutations in *oprD*, but not with those previously shown to upregulate *ampC* or *mexAB*-*oprM* **(Table 1)**. Mutations in *pirR* and *oprD* were particularly enriched among hypermutators **(Table 1**, **Fig. 3B)**. Importantly, all mutations were observed across multiple strain lineages **(Table S3)**, and FDC-heteroresistant isolates and hypermutators represented at least 7 distinct sequence types **(Fig. 3C)**.

**Figure 3.**
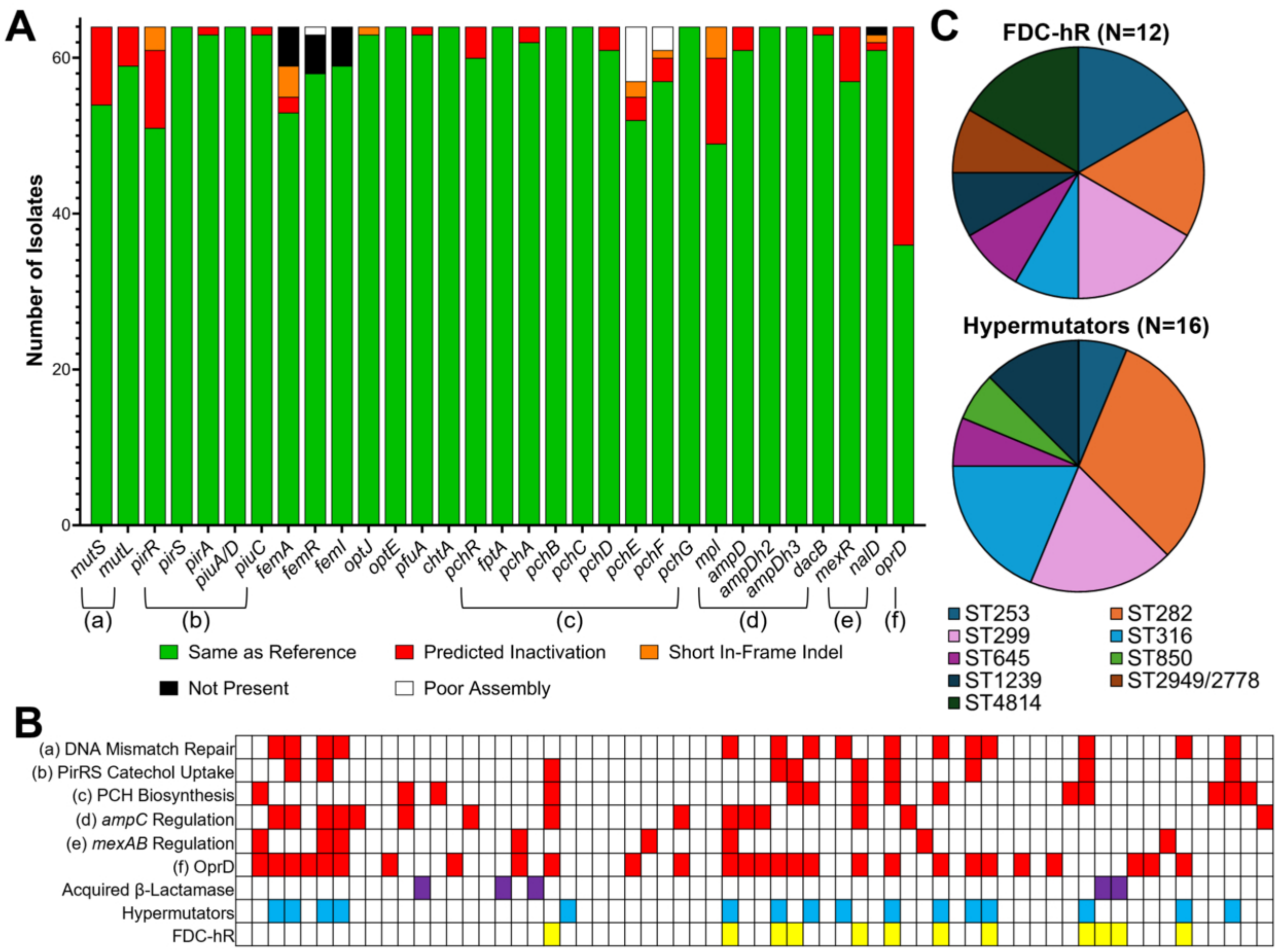
FDC heteroresistance is significantly associated with preexisting mutations in FDC uptake pathways. **(A)** Mutations in genes involved in FDC import, AmpC activity, or MexAB-OprM-dependent drug efflux in pediatric CF isolates. Mutations for each strain are detailed in **Table S3**. **(B)** Genotype and observed phenotype for each isolate (column). Red boxes represent mutations predicted to inactivate genes involved in DNA mismatch repair, PirRS-regulated catecholate siderophore uptake, ferripyochlin uptake (pyochelin biosynthesis), *ampC* regulation, *mexAB*-*oprM* regulation, or *oprD* function. Purple boxes represent strains that have acquired genes encoding OXA-2 family β-lactamases. Blue boxes represent hypermutators. Yellow boxes represent FDC-heteroresistant isolates. **(C)** Multi-locus sequence typing (MLST) for FDC-heteroresistant isolates (top) and hypermutators (bottom).

Since acquired β-lactamases, particularly serine carbapenemases and metallo-β-lactamases, have been associated with decreased FDC susceptibility in *P. aeruginosa* (41), we also examined whether heteroresistant isolates harbored these or other acquired enzymes. Consistent with the established epidemiology of carbapenem-resistant *P. aeruginosa* in the United States, where resistance is typically mediated by chromosomal mutations in intrinsic pathways rather than through acquired β-lactamases (42), none of the CF isolates harbored known carbapenemases. Most strains (n = 59/64) did not encode any β-lactamase beyond the intrinsic AmpC and PoxB (OXA-50) enzymes. Genes encoding OXA-2-like enzymes (OXA-2, OXA-1084) were identified in five isolates, of which two were FDC-heteroresistant **(Fig. 3B)**.

### FDC heteroresistance is not driven by pyoverdine production

Previous studies identified pyoverdine production as an intrinsic defense mechanism against FDC in *P. aeruginosa*. The major siderophore pyoverdine exhibits exceptionally high affinity to ferric iron (K_d_ = 10^-32^ M) (43), preventing FDC from chelating the metal and entering the bacterium via TonB-dependent siderophore receptors (40, 44). In the laboratory strain PA14, pyoverdine biosynthetic mutants were less susceptible to FDC (30). We examined the relationship between pyoverdine production and FDC susceptibility in our panel of CF isolates. For strains that displayed detectable levels of pyoverdine production, there was significant correlation between pyoverdine production and decreased susceptibility to FDC (smaller zone of inhibition by disk diffusion) **(Fig. 4A)**. However, for the entire panel of isolates (i.e.: including strains that have abolished production), there was no statistically significant correlation **(Fig. 4B)**, partially due to the enrichment of pyoverdine-null, heteroresistant isolates **(Fig. 4C)** that were less susceptible to FDC **(Fig. 2E)**. The pyoverdine-null phenotype was also significantly associated with hypermutability **(Fig. S2)**. We additionally measured pyoverdine production in the 6 heteroresistant isolates from the POP cohort **(Fig. 1D)** and observed that hypermutators had abolished or nearly abolished pyoverdine production while non-hypermutators exhibited pyoverdine levels comparable to that of PA14 **(Fig. 4D)**. These results indicated that FDC heteroresistance was not driven by increased pyoverdine production and strains with abrogated production were unexpectedly at higher risk for FDC nonsusceptibility.

**Figure 4.**
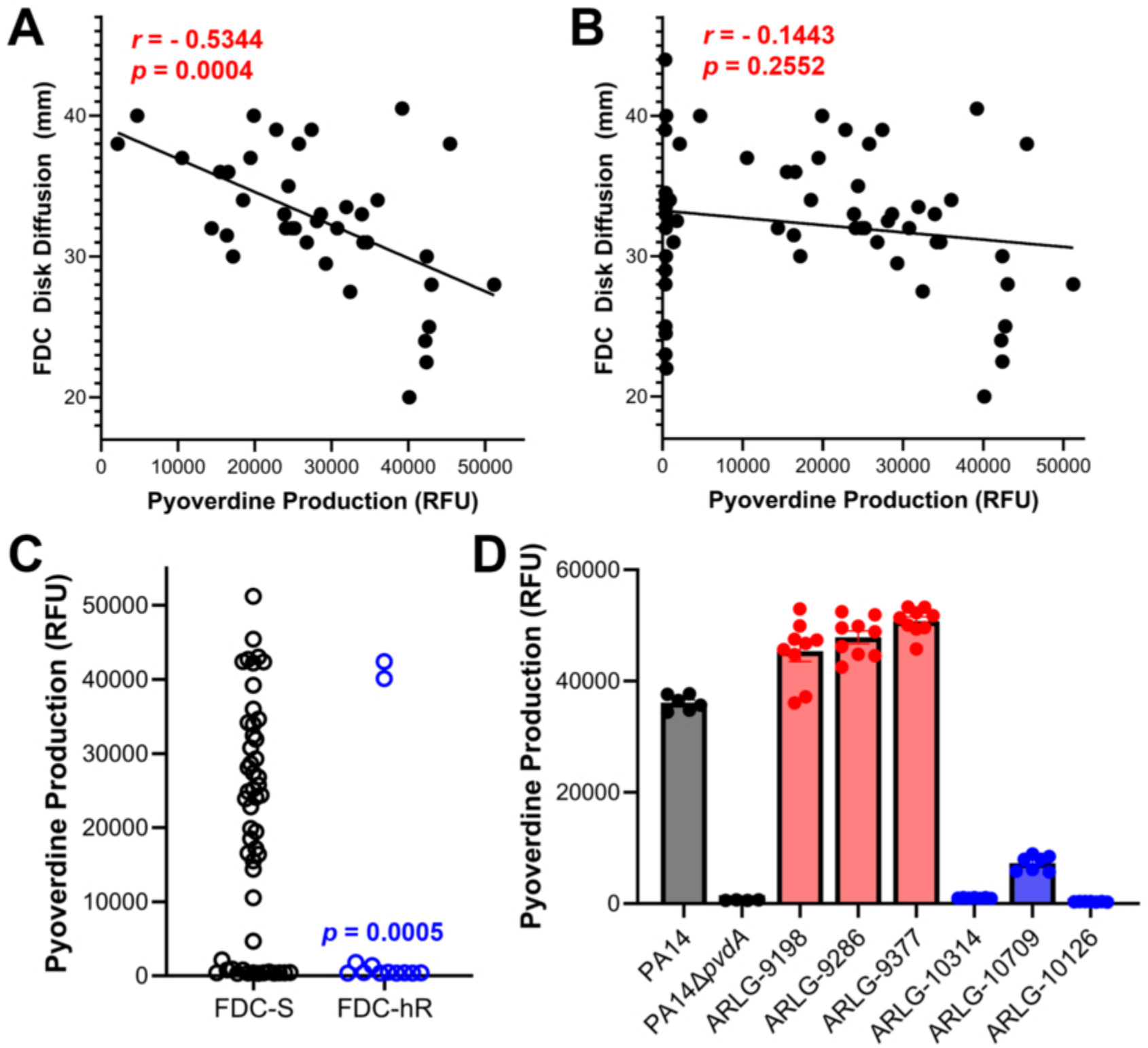
FDC heteroresistance in CF isolates is not driven by pyoverdine production. (A, **B)** Correlation between pyoverdine production and FDC susceptibility (disk diffusion diameter) for isolates with detectable levels of pyoverdine production **(A)** or all isolates **(B)**. **(C)** Pyoverdine production by FDC-susceptible or heteroresistant CF isolates. **(D)** Pyoverdine production by FDC-heteroresistant isolates from the POP cohort. Black: laboratory strain PA14 and pyoverdine biosynthetic mutant PA14Δ*pvdA*. Red: non-hypermutators. Blue: hypermutators. Enrichment analyses of pyoverdine nonproducers in **C** was performed by Fisher’s Exact Test.

Since the loss of pyoverdine production has been associated with long-term adaptation to the CF lung (45), we also examined if heteroresistant CF isolates exhibited other hallmarks of chronic infection including decreased virulence. Based on previous surveys of these isolates, we determined whether FDC heteroresistance was associated with decreased quorum-sensing activity (rhamnolipid production) (46) or acute virulence against the *C. elegans* nematode host (38). FDC-heteroresistant strains displayed decreased rhamnolipid production but did not have a statistically distinct virulence profile against *C. elegans* **(Fig. S2A-C)**. However, we found that genomic determinants of FDC heteroresistance, namely hypermutability **(Fig. S2D-F)** and mutations in *pirR* **(Fig. S2G-I)** or the pyochelin biosynthetic pathway **(Fig. S2J-L)**, were all significantly associated with reduced acute virulence factor (pyoverdine, rhamnolipid) production and attenuated pathogenicity in *C. elegans*.

### Recapitulation of FDC heteroresistance in the laboratory strain PA14

Based on our characterization of FDC-heteroresistant isolates, we assessed if hypermutability led to a heteroresistant phenotype in the laboratory strain PA14. Introduction of a *mutS* in-frame deletion mutation in the wild-type background did not affect FDC susceptibility by disk diffusion testing **(Fig. 5A)**, but increased broth microdilution MICs from 0.03 to 0.25 µg/mL **(Fig. 5B)**, although this remained below the CLSI susceptibility breakpoint of ≤4 µg/mL. The PAP results for the PA14Δ*mutS* strain did not meet the Δlog_10_ CFU/mL > −6 nor PAP-AUC > 80 thresholds for FDC heteroresistance **(Fig. 5C)** (19, 21). We previously characterized PA14 mutants in the pyoverdine biosynthetic mutant (Δ*pvdA*) background, introducing targeted mutations in *pirR*, *fptA*, and *cpxS* analogous to those found in FDC-non-susceptible clinical isolates (30). Using these strains, we introduced the *mutS* deletion mutation into a PA14 mutant representing a “mock” CF isolate (PA14Δ*pvdA*Δ*pirR*Δ*oprDcpxS*_Δ86-96_, referred to as PA14 hR) to emulate a pyoverdine-null strain with preexisting mutations that affect FDC susceptibility (decreased import by Δ*pirR* and Δ*oprD*; increased drug efflux by *cpxS*_Δ86-98_) (30). PA14 hR displayed a susceptible FDC MIC of 0.5 µg/mL, but a heteroresistant phenotype on PAP (Δlog_10_ CFU/mL −4.8, AUC: 93.33). A PA14Δ*pvdA*Δ*pirR*Δ*fptA* mutant lacking the ferripyochelin receptor FptA (primary FDC import pathway in PA14) exhibited similar MICs to that of the PA14 hR mutant (0.5 µg/mL, **Fig. 5B**), but did not harbor resistant subpopulations by PAP (Δlog_10_ CFU/mL −7.3, AUC: 58.38) **(Fig. 5C)**, indicating that reduced drug import in a non-hypermutator was not sufficient for heteroresistance. After culturing in drug-free medium, FDC-resistant subpopulations from PA14 hR exhibited a >1-log significantly higher survival on FDC than the parental strain **(Fig. 5D)**. We also examined the susceptibility of the PA14 hR mutant to other antipseudomonal β-lactams. Compared to the wild-type strain, PA14 hR exhibited an increase in MIC for all drugs tested but remained susceptible to imipenem-relebactam, ceftazidime, ceftazidime-avibactam, ceftolozane-tazobactam, and cefepime **(Table S4)**. These findings suggest that mutations that decrease *P. aeruginosa* susceptibility to FDC and other antipseudomonal β-lactams may facilitate the emergence of FDC heteroresistance in a hypermutator strain.

**Figure 5.**
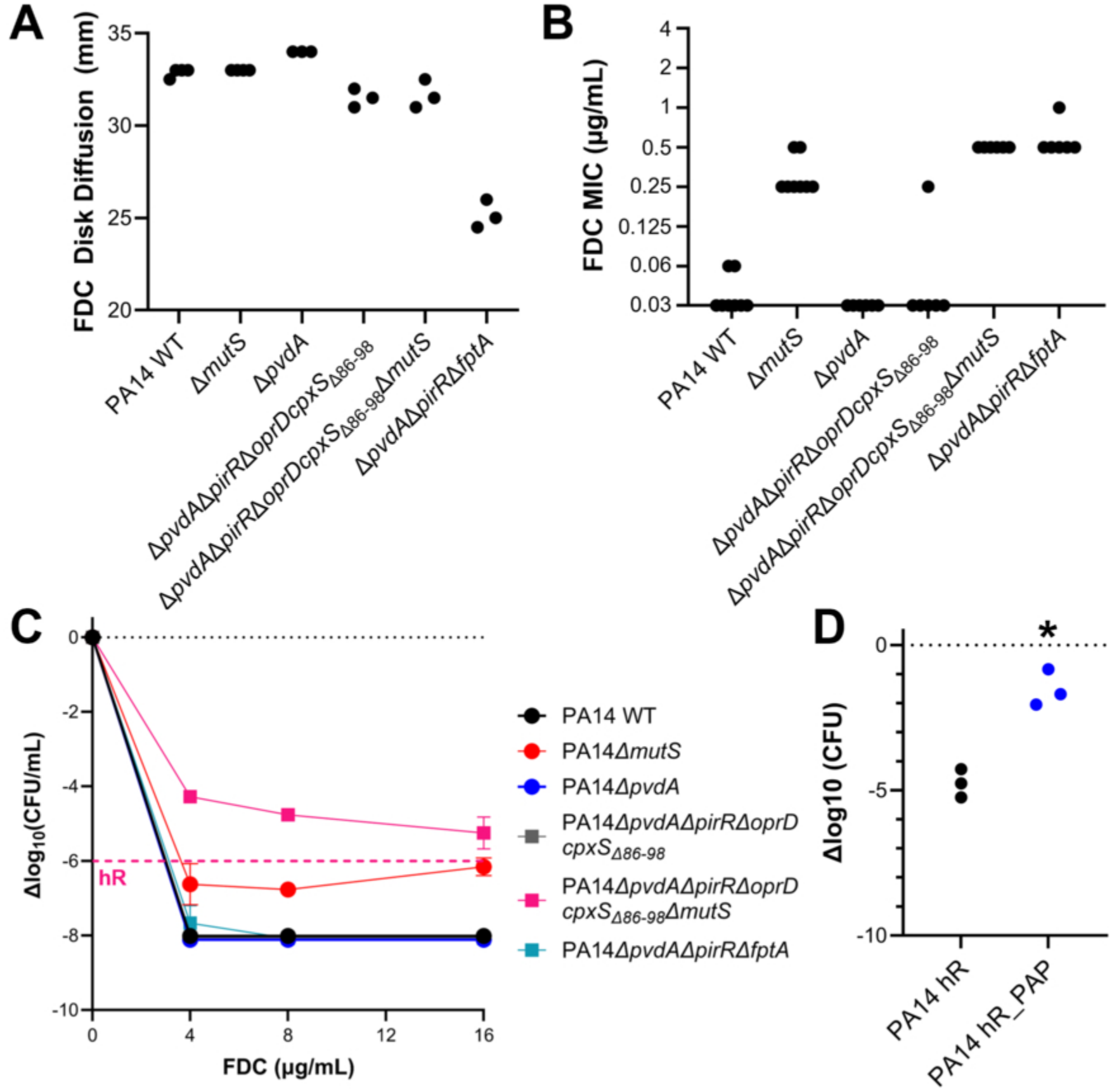
Disruption of the DNA mismatch repair system in a PA14 mutant carrying preexisting mutations in FDC resistance pathways confers heteroresistance. (A, **B)** FDC susceptibility for PA14 mutants. FDC disk diffusion diameters **(A)** and broth microdilution MICs **(B)** were interpreted after 16-20 h growth. **(C)** FDC PAP curves for PA14 mutants. **(D)** Bacterial population (CFU/mL) on Mueller-Hinton agar supplemented with 8 µg/mL FDC, relative (Δ) to that of no drug control, after 48 h growth. Black: PA14 hR parental strain. Blue: subpopulations selected on 8 µg/mL FDC **(C)** passaged in antibiotic-free medium. * corresponds to *p* < 0.01 based on unpaired *t* test with Welch’s correction.

### The β-lactam enhancer zidebactam suppresses FDC heteroresistance

Finally, we aimed to identify therapeutic strategies for overcoming FDC polyclonal heteroresistance. While pure β-lactamase inhibitors may protect FDC in the setting of changes in the expression of AmpC **(Table S2)** or some acquired β-lactamase enzymes, this approach is less likely to be effective in strains with preexisting mutations that impair FDC import. Zidebactam is a bicyclo-acyl hydrazide that inhibits class A and C serine β-lactamases including AmpC, but also strongly inhibits penicillin binding protein 2 (PBP2), synergizing with PBP3-targeting drugs such as cefepime to kill *P. aeruginosa* (47). Since FDC also targets PBP3, we investigated whether the dual inhibition of AmpC and PBP2 by zidebactam would suppress the emergence of drug-resistant subpopulations during FDC exposure at the resistance breakpoint (8 µg/mL). As a control, we utilized the diazabicyclooctane (DBO) avibactam, which inhibits AmpC but does not have strongly inhibitory activity against PBP2 in *P. aeruginosa*. We first examined the effect of FDC with avibactam or zidebactam under PAP conditions (inhibitors added to the agar medium at 8 µg/mL) in PA14 hR and representative heteroresistant hypermutators from CF and POP isolates. In the majority of strains (n = 5/7), inhibition of AmpC by avibactam was sufficient to significantly suppress FDC heteroresistance, but in nearly all cases (n = 6/7), zidebactam showed at least an order of magnitude greater suppressive activity **(Fig. 6)**, with no significant difference between the two drugs in the remaining strain **(Fig. 6A)**. Zidebactam alone generally (n = 5/7) did not affect bacterial viability **(Fig. 6)**, indicating that the drug synergized with FDC to inhibit heteroresistant strains. To determine the utility of FDC-zidebactam treatment for chronic lung infection, we tested the combination in synthetic cystic fibrosis sputum medium (SCFM2) (48) for PA14 wild-type and the heteroresistant mutant PA14 hR. After 24 h exposure, there was a significant difference in the mean Δlog_10_ CFU/mL between PA14 WT and PA14 hR (−7.8 vs −4.8, *p* < 0.001) **(Fig. 6H)**. Under these host-simulated conditions, zidebactam synergized with FDC to suppress the emergence of resistant subpopulations.

**Figure 6.**
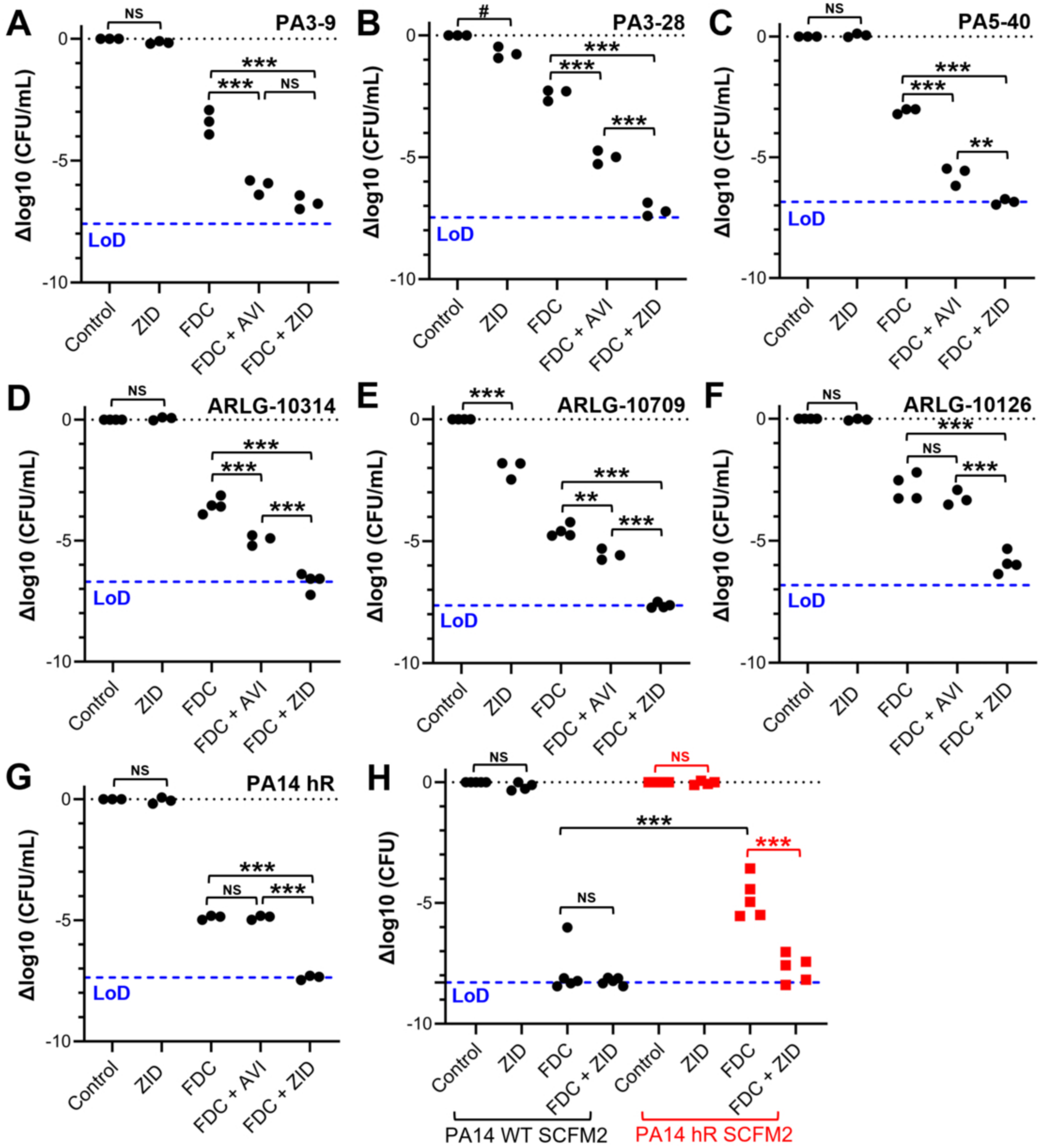
β-Lactamase and PBP2 dual inhibitor zidebactam suppresses FDC heteroresistance. (A-G) Bacterial population (CFU/mL) on Mueller-Hinton agar supplemented with 8 µg/mL FDC, 8 µg/mL zidebactam (ZID), FDC-avibactam (AVI) (8-8 µg/mL), or FDC-ZID (8-8 µg/mL) relative (Δ) to that of no drug control after 48 h growth for PA14 hR (PA14Δ*pvdA*Δ*pirR*Δ*oprDcpxS*_Δ86-98_Δ*mutS*), FDC-heteroresistant hypermutators from CF isolates (PA3-9, PA3-28, PA5-40), and FDC-heteroresistant hypermutators from the POP cohort (ARLG-10314, ARLG-10709, ARLG-10126). Blue dotted lines represent limit of detection of the assay. **(H)** Surviving bacterial population (CFU/mL) after 24 h exposure to 8 µg/mL FDC, 8 µg/mL ZID, or FDC-ZID (8-8 µg/mL) in synthetic cystic fibrosis medium (SCFM2) relative (Δ) to that of no drug control for PA14 wild-type (black) and PA14 hR (red). NS corresponds to *p* > 0.05, # corresponds to *p* < 0.05, ** corresponds to *p* < 0.001, and *** corresponds to *p* < 0.0001 based on one-way ANOVA with Tukey’s multiple comparisons test.

## Discussion

In this study, we examined the genomic features associated with FDC polyclonal heteroresistance in *P. aeruginosa* starting with a previously characterized panel of carbapenem-resistant isolates from the Prospective Observational Pseudomonas (POP) study, where 15.1% of strains were FDC-heteroresistant (22). Heteroresistant isolates were reported to evade standard susceptibility testing methods such as disk diffusion and broth microdilution in iron-depleted medium, but harbored drug-resistant subpopulations (surviving population within 10^-6^ CFU/mL at the resistance breakpoint of 8 µg/mL) when examined by population analysis profile (PAP) (22). From these isolates, we observed that heteroresistance was significantly associated with hypermutators carrying mutations in the DNA mismatch repair genes *mutS* or *mutL*. Hypermutators exhibited FDC polyclonal heteroresistance, where resistant subpopulations represented genetically distinct clones with mutations in TonB-dependent receptor pathways predicted to impair FDC import. Drug-resistant subpopulations from non-hypermutators were not enriched for these mutations. While we did not characterize the mechanism of heteroresistance for non-hypermutators in this study, these isolates harbored genes encoding the New Delhi metallo-β-lactamase (NDM) or Vietnamese extended-spectrum β-lactamase (VEB), which were significantly associated with FDC heteroresistance in our previous analysis (22). Others have demonstrated that acquired β-lactamases can lead to monoclonal/unstable FDC heteroresistance via stochastic gene copy number amplification (18).

We also observed that *P. aeruginosa* isolates from CF patients were at high risk for FDC polyclonal heteroresistance due to the higher proportion of hypermutators, and in our panel, ∼19% of strains were identified as heteroresistant (n = 12/64). This is largely consistent with a recent study by Greenberg and colleagues examining polyclonal heteroresistance across several classes of antibiotics (excluding FDC) in CF isolates (17). Heteroresistance was similarly associated with hypermutator phenotypes driven by mutations in *mutS* or *mutL* and the presence of preexisting resistance determinants, and these isolates readily evaded detection by standard diagnostic methods. *P. aeruginosa* hypermutators have also been shown to harbor large fluoroquinolone-resistant subpopulations that are observable by PAP (16, 49).

However, hypermutability alone was not sufficient for polyclonal heteroresistance to cefiderocol. Genomic analysis of CF isolates revealed that heteroresistant strains were also significantly enriched for preexisting mutations in FDC uptake pathways (*pirR*, pyochelin biosynthetic genes, *oprD*). We were able to recapitulate polyclonal heteroresistance in the laboratory strain PA14 through disruption of the DNA mismatch repair system (Δ*mutS*) in a mutant with changes analogous to those identified in heteroresistant clinical isolates. We similarly reported that preexisting mutations in the *pirRS* catechol uptake pathway were significantly associated with heteroresistance in the POP cohort (22). Notably, *pirR* was a frequently disrupted gene in at least two other surveys of *P. aeruginosa* clinical strains collected prior to agency approval of FDC, including a collection of chronic lung infection isolates from NCFB patients (13, 21), suggesting that *pirR* may play a role in bacterial fitness or virulence *in vivo*, possibly outside its paradigmatic function as a regulator for PirA and PiuA/D (34). Notably, the prevalence of *pirR* mutations were higher from chronic infection isolates (∼25% from NCFB (13), ∼20% from CF) than panels of nonspecific clinical strains (<5%) (20, 22), and we observed that *pirR* mutants in our study had also lost the ability to produce pyoverdine. While the precise biological reason for the loss of pyoverdine production remains unresolved, most models characterize pyoverdine as an acute virulence factor (38, 50–52) required for the production of several secreted toxins including the translational inhibitor exotoxin A (53). During chronic colonization in the CF lung, *P. aeruginosa* has been shown to adapt its iron acquisition strategy to preferentially utilize heme over ferric iron (scavenged by siderophores) (45). Pyoverdine is also an energetically costly molecule to produce, requiring at least 14 biosynthetic enzymes including nonribosomal peptide synthetases (54), and biosynthetic mutants emerge as “cheaters” with a competitive advantage in a mixed population (55, 56). Similarly, *lasR* mutants have been frequently identified among CF isolates that take advantage of quorum-sensing-regulated proteases (e.g.: elastase LasB) produced by noncheaters (57–59). Among our CF isolates, strains harboring mutations associated with FDC heteroresistance exhibited the hallmarks of chronic infection: decreased acute virulence against *C. elegans* hosts and the loss of rhamnolipid (decreased quorum-sensing activity) and pyoverdine production, suggesting that while these strains are likely more difficult to treat, the clinical impact of polyclonal heteroresistance may be attenuated by decreased virulence.

Furthermore, the genomic profiles of resistant subpopulations from heteroresistant hypermutators supported the established trajectory of FDC resistance in *P. aeruginosa*, where disruption of the catecholate siderophore and ferripyochelin uptake genes are first step mutations towards resistance (30, 60). However, we also identified mutations in other TonB-dependent receptors as well as *tonB1* and *oprD* upon FDC exposure. Notably, while OprD is best known as the outer membrane porin required for carbapenem entry, at least one previous study has demonstrated that disruption of the *oprD* coding region has a moderate impact on FDC susceptibility (27), suggesting that OprD is likely a minor route for FDC uptake. To a lesser extent, FDC exposure also led to the selection of mutations in *ampC* and *ampC* regulatory elements (e.g.: *mpl*). These findings are consistent with studies where amino acid substitutions in AmpC increased the hydrolytic spectrum of the enzyme, decreasing bacterial susceptibility to ceftolozane-tazobactam and FDC (39, 61).

These resistance patterns prompted us to explore whether AmpC inhibitors would synergize with FDC. Avibactam was active against most heteroresistant isolates, significantly suppressing the emergence of resistant subpopulations on PAP. While we did not observe significant association between mutations in *ampC*-regulatory pathways (mutations leading to *ampC* derepression) and FDC heteroresistance in this study, we previously reported that amino acid changes in AmpC, particularly those predicted to alter ceftolozane-tazobactam activity, may contribute to heteroresistance (22). However, avibactam was unable to completely inhibit these strains, likely due to resistance driven by FDC uptake mutations. Greater activity against heteroresistant strains was seen with the combination of FDC and zidebactam, a dual-action β-lactamase inhibitor that targets both AmpC and PBP2 (47). The PBP2-inhibitory activity synergized with FDC to further suppress the emergence of resistant subpopulations, even in strains where avibactam had no effect. These results suggest that β-lactam/β-lactamase inhibitor combinations currently under clinical development, FDC-xeruborbactam (ultra-broad spectrum β-lactamase inhibitor), or recently approved, cefepime-zidebactam (FEP-ZID) (62), may be effective in combating FDC-heteroresistant or resistant infections (25). We recently reported a case where FEP-ZID was successfully used as a salvage therapy for *P. aeruginosa* that was resistant to FDC and FDC-xeruborbactam (63), but others have already observed the emergence of FEP-ZID resistance via mutations that affect multidrug efflux activity (64). Additional effort will be needed to systematically examine the most effective use of these newer agents.

## Materials and Methods

### Bacterial Strains and Growth Conditions

Deidentified carbapenem-resistant *P. aeruginosa* isolates from the Prospective Observational Pseudomonas (POP) study were provided by the Antibiotic Resistance Leadership Group (42). Deidentified multidrug-resistant pediatric CF isolates were provided by Dr. Carolyn Cannon and sourced from St. Louis Children’s Hospital Cystic Fibrosis Center (St. Louis, MO) (38).

Iron-depleted Muller-Hinton II broth (IDMH) was prepared according to Clinical and Laboratory Standards Institute guidelines (CLSI M100 36^th^ Ed.) (32). Iron content was adjusted to < 0.03 mg/L using Chelex 100 resin (BioRad) and verified using a colorimetric iron detection assay (MQuant Iron Test, Millipore Sigma).

### Cefiderocol (FDC) Population Analysis Profile

FDC population analysis profile (PAP) was performed as previously described (21). In brief, 0.5 McFarland standard inoculum (O.D. 600 nm 0.08 – 0.1, corresponding to ∼10^8^ CFU/mL) of IDMH overnight cultures grown in a shaking incubator at 37 °C were serially diluted in phosphate buffered saline (PBS) (Millipore Sigma). 50 µL of each dilution was spotted onto Mueller-Hinton II agar plates supplemented with 0, 4, 8, and 16 µg/mL FDC (Shionogi). Agar plates were incubated at 37 °C and colony forming units (CFU) were counted after 48 h. Area under the curve (PAP-AUC) was calculated via the trapezoidal method with a baseline of −10 using GraphPad Prism 10 software (21). For experiments with β-lactamase inhibitors (avibactam, zidebactam), inhibitors were added to the agar medium at 8 µg/mL with or without 8 µg/mL FDC.

### Antimicrobial Susceptibility Testing

FDC broth microdilution testing was performed using 200-fold dilution of a 0.5 McFarland standard as the starting inoculum. The assay was performed in 96-well round bottom plates (Corning) (150 µL/well) for FDC concentrations 0.03 – 32 µg/mL in IDMH medium. Minimum inhibitory concentrations (MICs) were interpreted visually after 16-20 h incubation at 37 °C.

FDC disk diffusion testing was performed on Mueller-Hinton II agar using 30 µg FDC disks (Hardy Diagnostics) and 0.5 McFarland standard inoculum from IDMH overnight cultures. Zones of inhibition were measured after 24 h incubation at 37 °C.

Susceptibility testing for antipseudomonal β-lactams (meropenem, imipenem, ceftazidime, cefepime, aztreonam) and β-lactam/β-lactamase inhibitor combinations (imipenem-relebactam, ceftazidime-avibactam, ceftolozane-tazobactam) were performed on Mueller-Hinton II agar using antibiotic gradient strips (Liofilchem; bioMérieux) and 0.5 McFarland standard inoculum from overnight cultures grown in Mueller-Hinton broth. Minimum inhibitory concentrations (MICs) were interpreted after 16 − 20 h incubation at 37 °C.

### Next Generation Sequencing

For whole genome sequencing, CF isolates were grown in LB broth overnight (16 – 20 h) at 37° C in a shaking incubator and genomic DNA was isolated using a DNeasy UltraClean Microbial Kit (Qiagen). Illumina sequencing was performed at SeqCenter (Pittsburgh, PA) at ∼100X sequencing depth. Short-read sequences were assembled using SPAdes (version 3.14.1) (65) and annotated via Prokka (version 1.14.6) (66) using the PAO1 genome (NC_002516.2) as the reference (“trusted proteins”) database. Mutation analyses are detailed in **Supplementary Materials and Methods**.

### Statistical Analysis

Student’s *t*-test, one-way ANOVA with multiple comparisons tests, Fisher’s exact test, and correlation analysis were performed using GraphPad Prism 10.

## Data Availability

Whole genome sequencing data is available at the National Center for Biotechnology Information (NCBI) website, Bioproject accession number PRJNA1522410.

## Acknowledgements

This study was supported by the National Institute of Allergy and Infectious Diseases (NIH/NIAID) grants R21 AI175821 and R21 AI190338 awarded to WRM and Cystic Fibrosis Foundation (CFF) grant KANG25F0 awarded to DK. DK was supported by a training fellowship administered by the Gulf Coast Consortia, Antimicrobial Resistance Training Program in the Texas Medical Center (AMR-TPT), that was funded by the NIH/NIAID grant T32 AI179595. MW was supported by the NIH/NIAID training grant T32 AI055449. NVK was supported by NIH/NIAID grants R21 AI176089 and R21 AI193182. CAA was supported by the NIH/NIAID grants K24 AI121296, R01 AI148342, R01 AI134637, and P01 AI152999. Bacterial isolates from the Prospective Observational Pseudomonas (POP) study were obtained from the Antibacterial Resistance Leadership Group (ARLG) Biorepository. The ARLG is funded by the National Institute of Allergy and Infectious Diseases of the National Institutes of Health under Award Number UM1AI104681. The content is solely the responsibility of the authors and does not necessarily represent the official views of the National Institutes of Health.

Transparency declarations − CAA has received royalties from UpToDate. WRM has received grant support from Merck and royalties from UpToDate. All other authors have no conflicts to disclose.

## Supplemental Figure Legends

**Figure S1. FDC heteroresistance is not associated with resistance to other antipseudomonal β-lactam drugs.** Number of FDC-susceptible or heteroresistant CF isolates that are susceptible or nonsusceptible (intermediate, resistant) to aztreonam **(A)**, cefepime **(B)**, ceftazidime **(C)**, meropenem **(D)**, or piperacillin-tazobactam **(E)** according to medical laboratory testing (38).

**Figure S2.** Genomic features that drive FDC heteroresistance are also associated with decreased pyoverdine and rhamnolipid production and attenuated virulence against *C. elegans*. (A-C) Pyoverdine production, rhamnolipid production, and virulence against *Caenorhabditis elegans* for FDC-susceptible (black) and FDC-heteroresistant (blue) strains. Rhamnolipid production by CF isolates was surveyed in a previous study (46). Virulence profiles of CF isolates against *C. elegans* nematode hosts during Liquid Killing were surveyed in a previous study (38). **(D-L)** Pyoverdine production, rhamnolipid production, and virulence against *C. elegans* for hypermutators (red) **(D-F)**, strains with insertion, deletion, or frameshift mutations in *pirR* (magenta) **(G-I)**, or strains with insertion, deletion, or frameshift mutations in pyochelin biosynthetic genes (*pchADEFR*) (cyan) **(J-L)**. Black: strains with no mutations in these pathways. *p*-values were based on Mann-Whitney tests.

## Supplementary Tables

**Table S1. Missense mutations in DNA repair genes identified in hypermutators.**

**Table S2. Mutations in FDC resistance pathways in subpopulations of heteroresistant isolates.**

**Table S3. Preexisting mutations in FDC resistance pathways in CF isolates.**

**Table S4. Susceptibility of FDC-heteroresistant PA14 mutant to antipseudomonal β-lactams.**

**Table S5. List of primers used in this study.**

